# Generation and utility of a dicistrovirus replicon stabilized by a 3′ UTR poly(A) tail RNA stability element

**DOI:** 10.64898/2026.12.07.771937

**Authors:** Kavita Bitra, Yaohua Zhang, Ashley Wang, Reid Warsaba, Xinying Wang, Nadiyah Khan, Eric Jan

**Author notes:** contributed equally (Kavita Bitra, Yaohua Zhang).

## Abstract

*Dicistroviridae* and *Iflaviridae* are families of positive-sense, single-stranded RNA viruses that infect arthropods, including honeybee pathogens such as Israeli acute paralysis virus (a dicistrovirus) and deformed wing virus and sacbrood virus (iflaviruses). Insect viruses provide insights into virus–host interactions and may inform honeybee disease control and biopesticide development, but studies are limited by a scarcity of infectious clones. In this study, we synthesized cDNA clones of three iflaviruses (SeIV1, SeIV2 and HhV) and the dicistrovirus Plautia stali intestine virus (PSIV), and tested translation in Sf21 extracts and replication in S2 (Diptera), Sf9 (Lepidoptera) and AC20 (Hemiptera) cells. Only PSIV and SeIV2 RNAs directed viral protein synthesis *in vitro*, and several clones replicated in cells, but we recovered infectious virus only from PSIV. We then used the PSIV clone to build a reporter replicon that replicates in S2 cells, enabling reverse genetics approaches. As a first application, we examined a predicted triple-helix element in the PSIV 3′UTR related to the element for nuclear expression (ENE) of cellular and viral noncoding RNAs. The PSIV ENE-like element binds poly(A) RNA *in trans* through its U-rich bulge, and mutating the bulge reduces reporter and replicon activity. Our results establish PSIV as a tractable system for reverse genetics of dicistroviruses and support a model in which the ENE-like element sequesters the poly(A) tail to stabilize the viral RNA and promote viral replication.

## INTRODUCTION

Members of the families *Dicistroviridae* and *Iflaviridae* (order *Picornavirales*) are positive-sense, single-stranded RNA viruses that infect arthropods (1, 2). Their genomes are monopartite, linear, and approximately 8–11 kb. Iflaviruses encode a single polyprotein, whereas dicistroviruses encode two, a nonstructural polyprotein from the upstream open reading frame (ORF1) and a structural polyprotein from the downstream ORF (ORF2), each translated from its own internal ribosome entry site (IRES), located in the 5′ untranslated region (UTR) and the intergenic region (IGR), respectively (3). Host species include both beneficial and pest insects. In honey bees (*Apis mellifera*), the iflavirus deformed wing virus (DWV; species *Iflavirus aladeformis*) is the most prevalent viral pathogen and can contribute to colony losses (4). The dicistrovirus Israeli acute paralysis virus (IAPV; species *Aparavirus israelense*) has been associated with colony collapse disorder, although a causal role has not been established (5).

Insect viruses also serve as experimental models and as tools for pest management. Dicistroviruses such as cricket paralysis virus (CrPV) are established models for studying virus–host interactions in *Drosophila*, and the dicistrovirus triatoma virus has been proposed as a biopesticide (6). Conversely, these viruses can also complicate such applications: covert infection of the beet armyworm, *Spodoptera exigua*, with *Spodoptera exigua* iflavirus 1 and iflavirus 2 (SeIV1 and SeIV2) can affect the performance of baculovirus insecticides used against this pest (7).

Infectious cDNA clones are a cornerstone of reverse genetics for positive-sense RNA viruses, allowing viral genes and RNA elements to be analyzed by targeted mutagenesis. The first infectious clone of a dicistrovirus, developed for CrPV, was used to examine the effects of 5′ UTR variation in *Drosophila* S2 cells and adult flies (6). Reports for other dicistroviruses are limited. Reports on other dicistroviruses are limited. Infectious transcripts of black queen cell virus (BQCV) have been described, but no infectious clone was obtained (6, 8). The infectivity of an IAPV clone was demonstrated only by injecting RNA into adult bees, without genetic markers or replication-defective controls (9). Cloning has been more successful for the honey bee iflaviruses DWV and sacbrood virus (SBV) (10, 11). However, the infectivity of honey bee virus clones has largely been tested by injecting RNA into bees, because honey bee cell lines that support these viruses are scarce, and lepidopteran lines such as Sf9 may not be permissive (9, 12). CrPV therefore remains, to our knowledge, the only dicistrovirus with a well-characterized infectious clone. Comparable tools are unavailable for most other dicistroviruses and iflaviruses, including those that infect agricultural pests, an absence that limits study of their replication in cell culture.

Stink bugs (Hemiptera: Pentatomidae) are agricultural pests that are infected by both dicistroviruses and iflaviruses. Plautia stali intestine virus (PSIV) was isolated from the brown-winged green bug *Plautia stali* and is named for its multiplication in the insect’s intestine (13). Infected nymphs die within several days (14), and excrement from infected insects is thought to be the primary inoculum within a colony (13). The 8.8-kb PSIV genome contains two ORFs, with the capsid proteins encoded in the 3′ ORF (15). Stink bugs also harbor iflaviruses, such as Halyomorpha halys virus (HhV), which has been detected in four stink bug species (16). Reverse-genetic systems have not, to our knowledge, been described for any of these stink bug viruses.

Many viral and cellular RNAs resist decay through structures near their 3′ ends. The element for nuclear expression (ENE), originally named the expression and nuclear retention element, was discovered in the polyadenylated nuclear (PAN) RNA of Kaposi’s sarcoma-associated herpesvirus (KSHV) (17). The ENE contains a U-rich internal loop that clamps the poly(A) tail in a major-groove triple helix, blocking initiation of deadenylation-dependent decay (18). Related triple helices stabilize the cellular long noncoding RNAs MALAT1 and MENβ (19, 20), and a crystal structure of a double ENE has revealed several modes of poly(A) recognition (21). The poly(A) tail can also engage 3′ UTR elements in other ways; in alphaviruses, for example, a poly(A)–3′ UTR pseudoknot is essential for replication (22). A bioinformatic search identified ENE-like elements in six viral genomes, including that of the cytoplasm-replicating PSIV, suggesting that ENEs can also counteract cytoplasmic RNA decay (23). ENEs have since been predicted in several other dicistrovirus genomes (17). Whether such an element contributes to the replication of a dicistrovirus has not been tested.

In this study, we synthesized cDNA clones of the dicistrovirus PSIV and the iflaviruses SeIV1, SeIV2, and HhV, and tested their ability to direct translation in Sf21 extracts and to replicate in cell lines from three insect orders: *Drosophila melanogaster* S2 cells (Diptera), *Spodoptera frugiperda* Sf9 cells (Lepidoptera), and *Agallia constricta* AC20 cells (Hemiptera). Several clones replicated, but infectious virus was recovered only from the PSIV clone; this virus caused cytopathic effects in AC20 cells and could be serially passaged. We then generated a PSIV replicon in which the structural ORF (ORF2) was replaced with the Nanoluciferase (Nluc) coding sequence. Using this replicon together with biochemical assays, we show that the PSIV 3′ UTR contains an ENE-like element that interacts with poly(A) RNA through a U-rich bulge and contributes to reporter and replicon activity.

## RESULTS

### Generation of insect infectious clones

The first infectious clone of a dicistrovirus, developed for CrPV, has enabled reverse-genetic analysis of virus–host interactions in insects (6). Using a similar cloning strategy, we synthesized cDNAs corresponding to the genomes of three iflaviruses (SeIV1, SeIV2, and HhV) and the dicistrovirus PSIV, and cloned them into an expression vector containing a T7 promoter (Figure 1).

**Figure 1.**
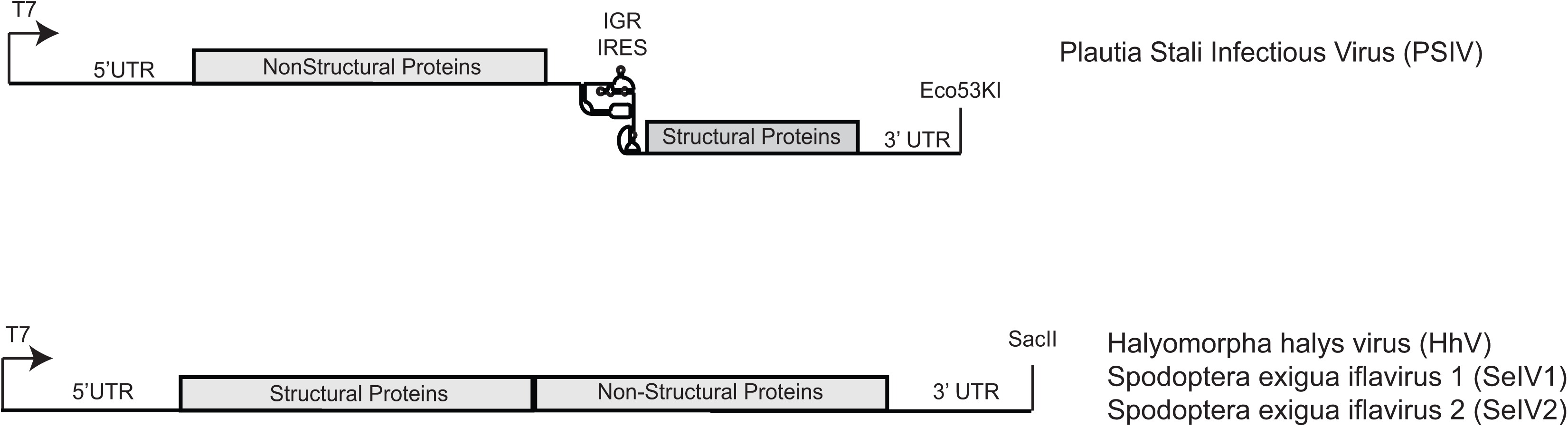
Schematic of infectious clones, PSIV, HhV, SeIV1, SeIV2.

We first determined whether the infectious clones can support translation in an insect Sf21 translation extract. RNAs were synthesized by in vitro transcription, and their integrity was confirmed on a denaturing RNA gel (Figure 2A). We incubated the RNAs in Sf21 extracts in the presence of [^35^S]-Met/Cys and monitored protein expression by SDS-PAGE. As described previously (6), the CrPV clone led to expression of precursor and processed mature non-structural and structural proteins (Figure 2B), indicating that CrPV polyprotein processing is supported in this lysate. Introduction of a stop codon within the N-terminus of CrPV ORF1 blocked translation of the non-structural proteins, including the CrPV 3C-like protease, and resulted in expression of only the unprocessed ∼140 kDa ORF2 structural polyprotein (Figure 2B).

**Figure 2.**
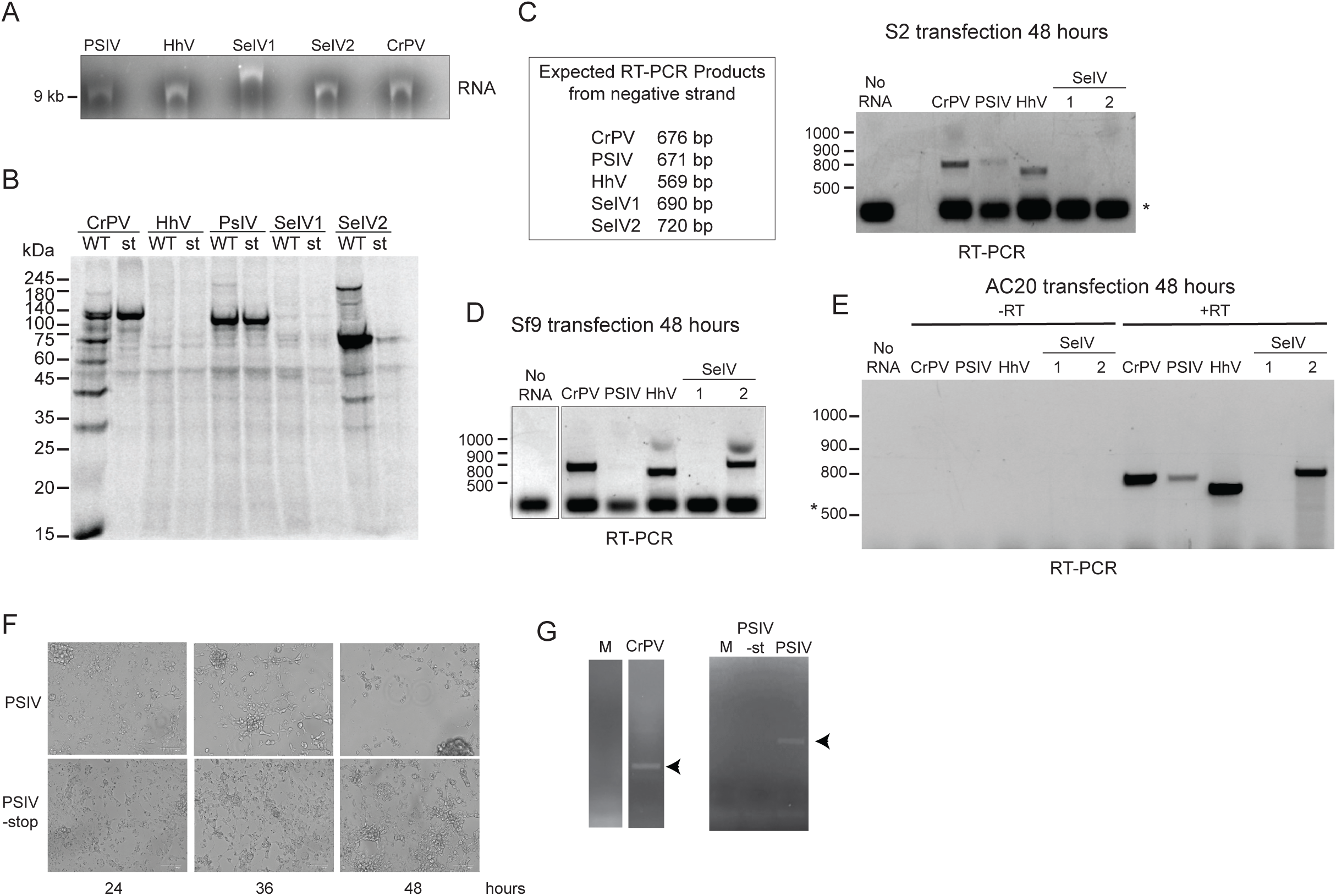
(A) RNA gel analysis of *in vitro* transcribed infectious clone RNAs. (B) In vitro translation. In vitro transcribed RNAs were incubated in Sf21 translation extracts with [^35^S]-methionine. Reactions were then loaded on an SDS-PAGE gel and analyzed by phosphorimager analysis. Shown is a representative gel from at least three independent experiments. (C-E) RT-PCR analysis of negative strand RNA of (C) AC20 cells, (D) S2 cells, or (E) Sf9 cells transfected with in vitro transcribed infectious clone RNAs. Shown are representative gels from at least two independent experiments. (F) RT-PCR analysis of negative strand RNA and (G) phase contrast images of AC20 cells infected with the indicated virus.

Similarly, the PSIV clone expressed only two proteins, at ∼130 kDa and ∼180 kDa, the predicted masses of the ORF1 and ORF2 polyproteins, respectively (Figure 2B). Thus, Sf21 extracts support translation of the PSIV clone but not polyprotein processing. Among the iflavirus clones, only SeIV2, but not HhV or SeIV1, resulted in translation of viral proteins (Figure 2B). Moreover, several SeIV2 proteins were observed, suggesting that polyprotein processing of this iflavirus is supported in Sf21 extracts. Translation of viral proteins was abolished when a stop codon was introduced within the open reading frame of the SeIV2 clone (Figure 2B). In summary, the PSIV and SeIV2 clones direct translation of viral proteins in Sf21 extracts *in vitro*.

### Replication in cell lines

We next investigated whether the infectious clones could replicate in insect cell lines representing three orders: *Drosophila melanogaster* S2 cells (Diptera), *Spodoptera frugiperda* Sf9 cells (Lepidoptera), and *Agallia constricta* AC20 cells (Hemiptera). In vitro transcribed RNAs were transfected into each cell line and two days after transfection, we harvested the cells, purified total RNA and used RT-PCR to determine whether negative-sense RNA was produced, which would indicate that replication from the infectious clone is occurring. We used a nested RT-PCR method that specifically amplifies negative-sense RNA (6). As shown previously (6), transfection of CrPV RNA into S2 cells yielded an RT-PCR product, indicating that negative-sense RNA was produced and that CrPV replicates in S2 cells (Figure 2C). Similarly, PSIV and HhV negative-strand RNA was detected, but not from cells transfected with SeIV1 or SeIV2, indicating that replication of SeIV1 and SeIV2 is not supported in S2 cells.

We then tested whether these clones could replicate in the lepidopteran Sf9 cell line. Transfection of CrPV, HhV and SeIV2 RNAs into Sf9 cells yielded RT-PCR products, suggesting that replication of these viruses is supported in Sf9 cells (Figure 2D). However, replication of PSIV and SeIV1 was not supported in this cell line.

Lastly, we tested the infectious clones in the hemipteran AC20 cell line (Figure 2E). At 48 hours after transfection, negative-sense RNA was detected in cells transfected with the CrPV, PSIV, HhV and SeIV2 clones, indicating that AC20 cells support replication of these viruses. No SeIV1 negative-sense RNA was detected in any of the transfected cell lines.

### PSIV produces CPE in AC20 cells following transfection and infection

Using AC20 cells as a model, we next addressed whether infectious virus can be transmitted, using three approaches. First, AC20 cells transfected with infectious clone RNAs were lysed to release virus particles, and the lysates were incubated with naïve AC20 cells. Cytopathic effects (CPE) were observed in cells infected with wild-type PSIV but not in cells infected with HhV (Figure 2F; HhV data not shown). PSIV was passaged in AC20 cells, producing CPE at each passage.

Second, to further validate that PSIV infection occurred, we monitored negative-strand RNA by RT-PCR. As a control, CrPV negative-strand RNA was detected in CrPV-infected cells. PSIV negative-strand RNA was detected in PSIV-infected cells but not in mock-infected cells (Figure 2G). We titered viral yield by end-point dilution and determined a titer of about 10⁵ ID₅₀/mL.

Third, to confirm that PSIV infection occurred, we transfected AC20 cells with a mutant PSIV (PSIV-STOP) containing a stop codon within the N-terminus of ORF1, which prevents viral translation and polyprotein processing (Figure 2). After transfection of AC20 cells with PSIV-STOP, we harvested and lysed the cells and incubated the lysate with naïve AC20 cells. These cells did not display CPE after 48 hours of incubation, and no PSIV negative-strand RNA was detected by RT-PCR (Figure 2F, 2G). In summary, the PSIV clone is infectious and can generate virus infection in AC20 cells.

### Generation of a PSIV replicon

We next examined whether a PSIV replicon can be generated. A PSIV replicon would be useful for studying specific steps of the viral life cycle, including viral translation and replication, and as a framework for agricultural applications. Using the PSIV infectious clone, we replaced the ORF2 structural protein coding region (nucleotides 6197–8632; accession number NC_003779) with the Nanoluciferase (NLuc) gene, which we named PSIV-NLuc (Figure 3A). We also generated a mutant PSIV-NLuc in which the catalytic residues of the RNA-dependent RNA polymerase (RdRp) were mutated to alanine (D1621A/D1622A), named PSIV-NLuc (RdRp mutant). We first tested translation of in vitro transcribed PSIV-NLuc replicon RNA in Sf21 translation extracts (Figure 3B). As a control, we generated a CrPV-NLuc replicon in which the structural protein ORF was replaced with NLuc. Incubating CrPV-NLuc RNA in Sf21 extracts led to expression of several proteins, indicating that viral translation and polyprotein processing occurred. Of note, a 22 kDa protein, presumably NLuc, was expressed, and NLuc enzymatic activity was detected (∼30K relative luminescence units). By contrast, PSIV-NLuc did not lead to expression of viral proteins, and only the predominant 22 kDa NLuc protein was expressed. NLuc enzymatic activity was similar to that in reactions containing CrPV-NLuc RNA (Figure 3B). Consistent with the results in Figure 2B, PSIV polyprotein processing was not supported in Sf21 extracts, but translation of NLuc was readily detected from PSIV-NLuc.

**Figure 3.**
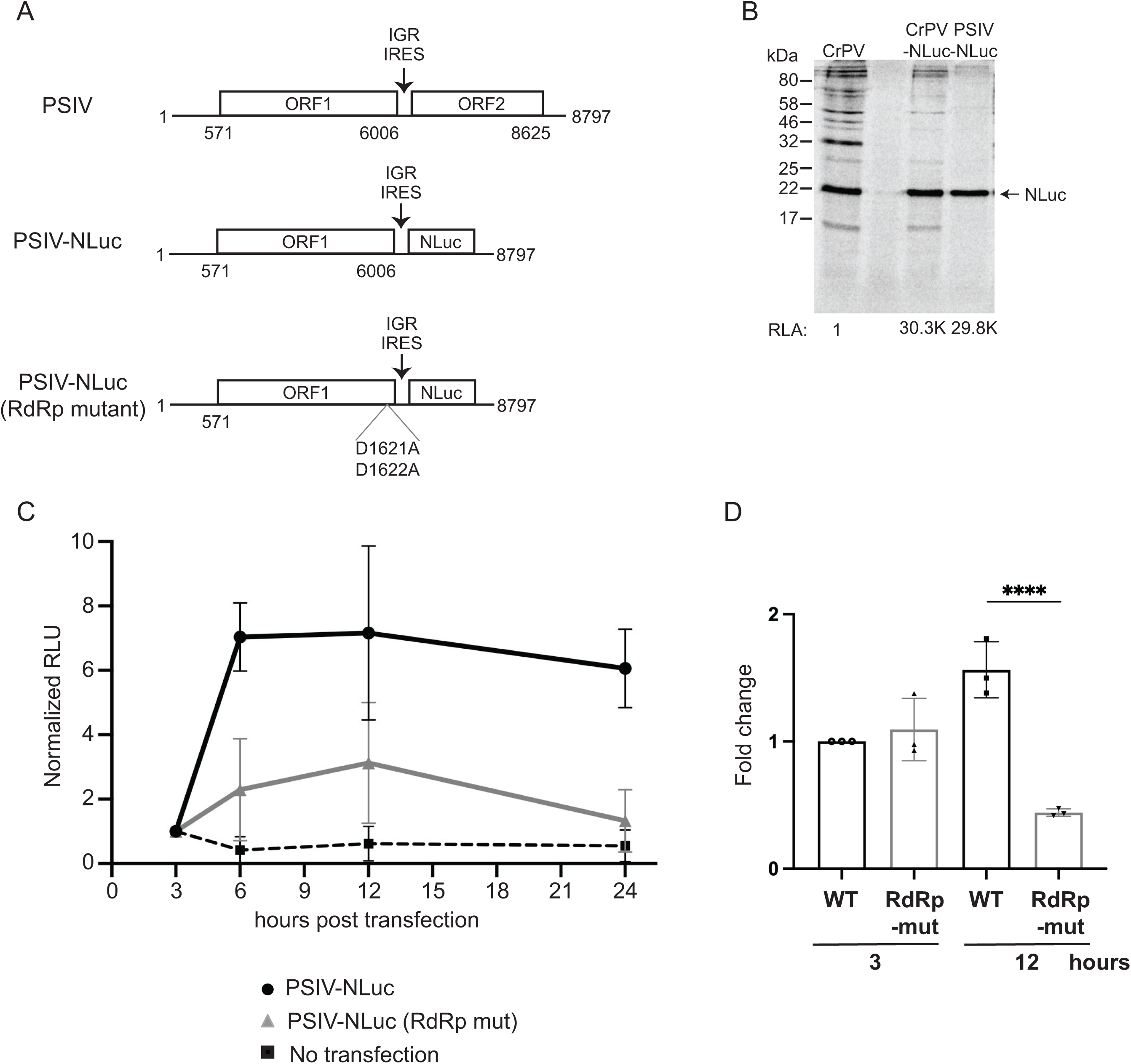
(A) Schematic of PSIV-NLuc replicons with nucleotide numbers denoted. PSIV-NLuc (RdRP mutant) contains mutations of the catalytic residues, D1621A and D1622A, within the RdRP. (B) Sf21 extracts containing [^35^S]-methionine were incubated with in vitro transcribed replicon RNA. Reactions were analyzed by SDS-PAGE analysis followed by phosphorimager analysis. NLuc enzymatic activity was also measured (below lanes). (C) NLuc enzymatic activities (y-axis) of lysates and (D) PSIV replicon RNA levels from S2 cells transfected with the indicated replicons at the indicated times after transfection (x-axis). Shown are averages from three independent experiments ± s.d.

We transfected *in vitro* transcribed wild-type PSIV-NLuc and catalytically inactive PSIV-NLuc (RdRp mutant) RNAs into Drosophila S2 cells and monitored NLuc activity at several times after transfection. We switched to S2 cells, which support PSIV replication (Figure 2C), because AC20 cells were technically challenging to maintain. Transfection of wild-type PSIV-NLuc RNA into S2 cells resulted in an increase in NLuc activity from 3 to 6 hours after transfection, and this activity was sustained over 21 hours after transfection (normalized to NLuc activity at 3 hours after transfection) (Figure 3C). By contrast, cells transfected with the replication-incompetent PSIV-NLuc (RdRp mutant) RNA showed reduced NLuc activity at all time points compared with cells transfected with wild-type PSIV-NLuc. To confirm that replication was occurring, we monitored PSIV negative-strand RNA by RT-qPCR (Figure 3D). Consistent with the NLuc expression, negative-strand RNA levels in cells transfected with wild-type PSIV-NLuc were increased at 12 hours post-transfection compared with the RdRp mutant. These results demonstrate that PSIV-NLuc is replicon-competent in S2 cells.

### PSIV 3′UTR contains a predicted ENE-like RNA stability element

The PSIV 3′ untranslated region (UTR) contains a bioinformatically predicted triple-helical RNA structure that is proposed to stabilize RNA (23). Because the PSIV element is predicted to form a similar triple helix with the poly(A) tail, but PSIV is a cytoplasmic RNA virus for which nuclear retention is not expected to apply, we refer to it as an ENE-like element. A previous study predicted a triple helix within the PSIV 3′UTR and showed that presence of PSIV ENE-like element within a beta-globin 3’UTR stabilized reporter RNA, albeit modestly (23) (Figure 4A). However, the structure of this element and its role in virus infection have not been examined in detail.

**Figure 4.**
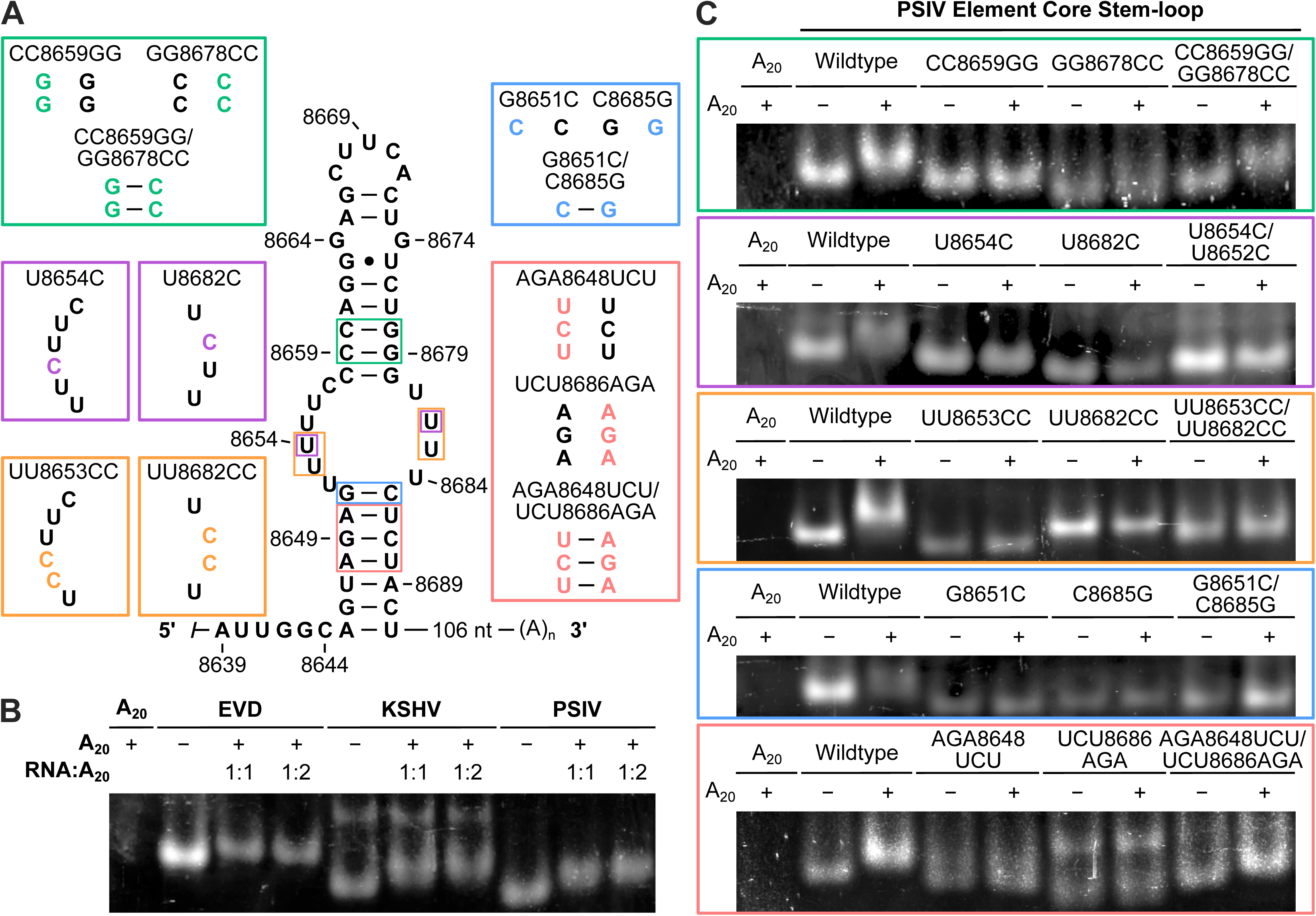
The bioinformatically predicted ENE-like element in the 3’ UTR of the PSIV genome interacts with a poly(A) sequence in trans in vitro. (**A**) The predicted secondary structure of the PSIV ENE-like element with nucleotide positions annotated relative to the viral genome. Lines between nucleotides indicate Watson-Crick base pairing, and the black circle indicates non-canonical base pairing. Boxes indicate mutations. (**B**) Native gel shift assay with wild-type PSIV ENE-like element RNA. In vitro transcribed RNA was folded with (+) or without (−) poly(A)_20_ in trans and resolved on a nondenaturing gel with 10 mM Mg^2+^. RNA:A_20_ denotes the molar ratio of the ENE-like RNA element to poly(A)_20_. (**C**) Native gel shift assays comparing the wild-type and mutant PSIV elements (PSIV ENE-like RNA to poly(A)_20_ ratio of 1:1).

### Interaction of a poly (A)_20_ RNA with PSIV ENE-like element

To investigate the role of the PSIV ENE-like element, we tested whether a poly(A) RNA oligonucleotide (20-mer; A20) interacts with it *in trans*, using two approaches. First, we incubated in vitro transcribed RNA of the predicted PSIV element with A20 RNA and monitored binding by native gel electrophoresis (Figure 4). Incubating the EVD and KSHV triple-helix element RNAs with increasing amounts of A20 led to a slower-migrating shift of the RNA at 10 mM Mg²⁺, consistent with an interaction between these elements and a poly(A) tail (Figure 4B). At 1 mM Mg²⁺, the RNA shift was reduced (Supplemental Figure S1). Similarly, incubating the PSIV element with A20 resulted in a slower-migrating shift of the RNA, indicating an interaction.

To address whether this interaction is specific, we generated a series of mutations based on the predicted PSIV secondary structure (Figure 4A). Single or double mutations in the single-stranded U-rich bulge (U8654C, U8682C, U8654C/U8682C, UU8653CC, UU8682CC and UU8653CC/UU8682CC) did not produce a slower-migrating shift when incubated with A20, consistent with the U-rich bulge being required for interaction with the poly(A) tail. The U-rich bulge is flanked by predicted upper and lower base-paired stems. Mutations that disrupted a single base pair within the lower stem (G8651C and C8685G), as well as the compensatory mutation (G8651C/C8685G), inhibited the slower-migrating shift with A20, suggesting that the nucleotide identities of G8651 and C8685 may be required for binding. Similarly, mutations that disrupted multiple base pairs of the upper or lower stem (CC8659GG, GG8678CC, AGA8648UCU and UCU8686AGA) blocked the A20-mediated shift, whereas the corresponding compensatory mutations restored the shift (Figure 4A). These results are consistent with A20 RNA interacting specifically with the predicted PSIV ENE-like structure.

To further support an interaction between A20 and the PSIV ENE-like element, we performed a thermal denaturation assay, monitoring RNA melting with SYBR Gold as the temperature was increased. Incubating the EVD ENE with A20 RNA produced a biphasic melting curve, with peaks at ∼55–60 °C and ∼75 °C, whereas the ENE alone displayed a muted profile, consistent with a previous study (24) (Figure 5). Similarly, incubating PSIV RNA with A20 resulted in a biphasic curve with melting peaks at ∼55–60 °C and ∼70 °C (Figure 5). We tested different MgCl₂ concentrations and A20:RNA ratios (Supplemental Figure S2) and found that the biphasic pattern was most pronounced at 10 mM MgCl₂ and a 1:1 ratio. Mutations within the U-rich bulge each disrupted the biphasic melting pattern observed with wild-type PSIV RNA and A20 (Figure 5C). Taken together, these results support a model in which the PSIV ENE-like element interacts with A20 RNA in *trans in vitro*, and this interaction depends on the internal U-rich bulge and the integrity of the flanking stems.

**Figure 5.**
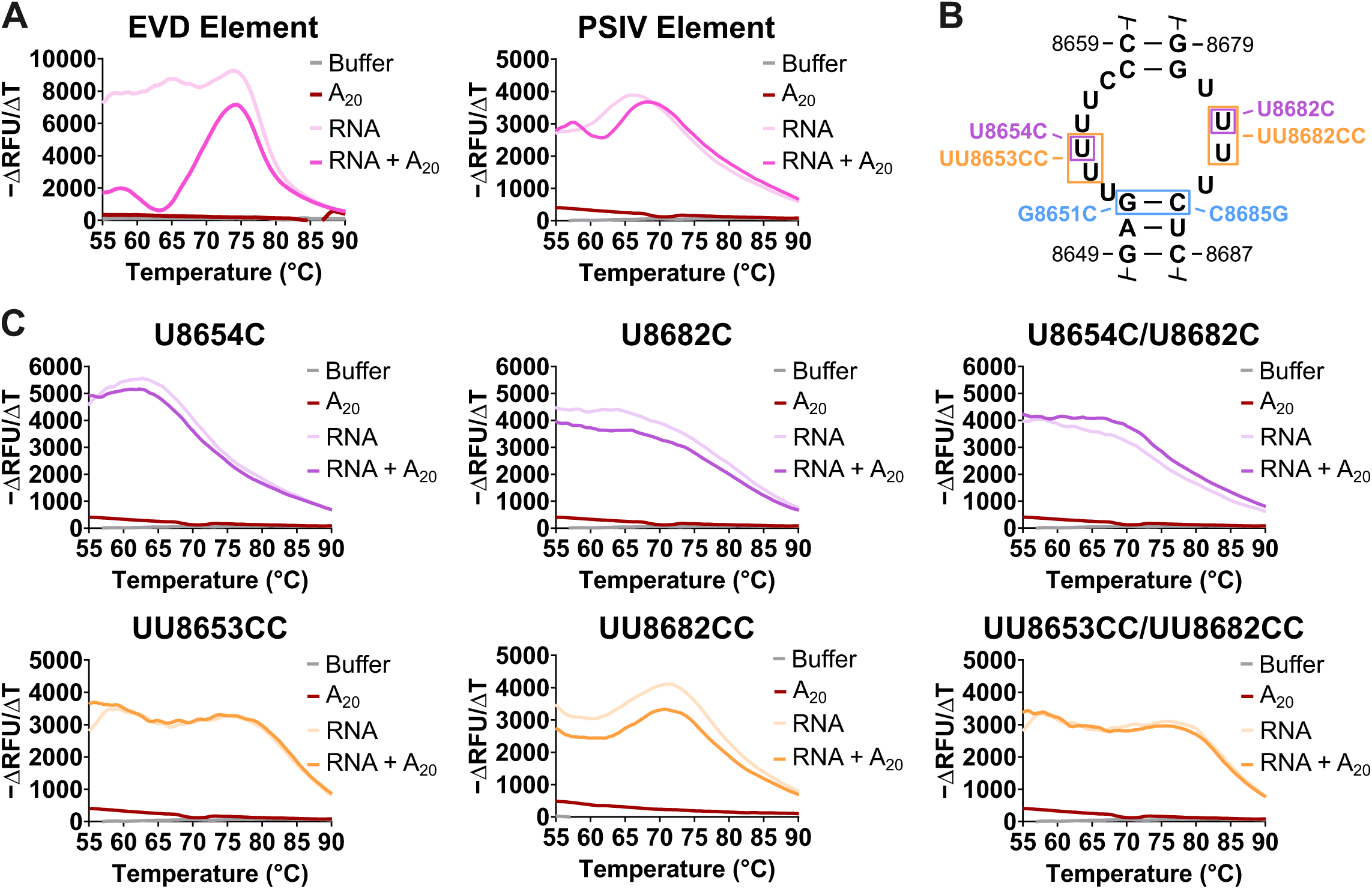
In vitro thermal denaturation assays support the interaction between the PSIV putative ENE-like element and poly(A)_20_ RNA in trans. (**A**) Thermal denaturation of wild-type EVD and PSIV ENE-like RNAs. In vitro transcribed RNA was folded with or without poly(A)_20_ in trans at a molar ratio of 1:1 and slowly heated to 95 ℃ in the presence of 10 mM Mg^2+^. SYBR Gold was added prior to denaturation and fluorescence signal (RFU, relative fluorescence unit) was monitored across the temperature range. (**B**) Nucleotide positions that were mutated for thermal denaturation assays. The upper and lower portions of the predicted structure are omitted from the diagram for simplicity. (**C**) Thermal denaturation of indicated mutant PSIV ENE-like elements. Plots are average from three independent experiments.

Next, we investigated whether a poly(A) tail can interact in cis with the PSIV ENE-like element, using the thermal denaturation assay. We generated PSIV RNAs with poly(A) tails of increasing length in 10-nucleotide increments, from A0 to A60 (Supplemental Figure S3A). The melting curves for A0 to A30 were similar, each displaying a single broad melting peak at ∼65–70 °C. By contrast, longer poly(A) tails resulted in a biphasic profile with an additional melting peak at ∼75–80 °C. These results suggest that the poly(A) tail can interact *in cis* with the PSIV ENE-like element.

### Effects of the PSIV ENE-like element on RNA stability and replicon activity

We next tested the effect of mutating the U-rich bulge on NLuc reporter RNAs containing the wild-type or mutant PSIV 3′UTR. We generated *in vitro* transcribed reporter RNA that contains the natural 5’ and 3’UTRs of PSIV. Transcribed RNAs were post-transcriptionally polyadenylated. Transfection of the mutant reporter RNAs (U8654C, U8682C and U8654C/U8682C) into S2 cells resulted in lower NLuc activity (∼20%) than transfection of reporters containing the wild-type 3′UTR (Figure 6B). These results are consistent with the U-bulge region of the PSIV ENE-like element interacting with the 3′ poly(A) tail to stabilize the mRNA.

**Figure 6.**
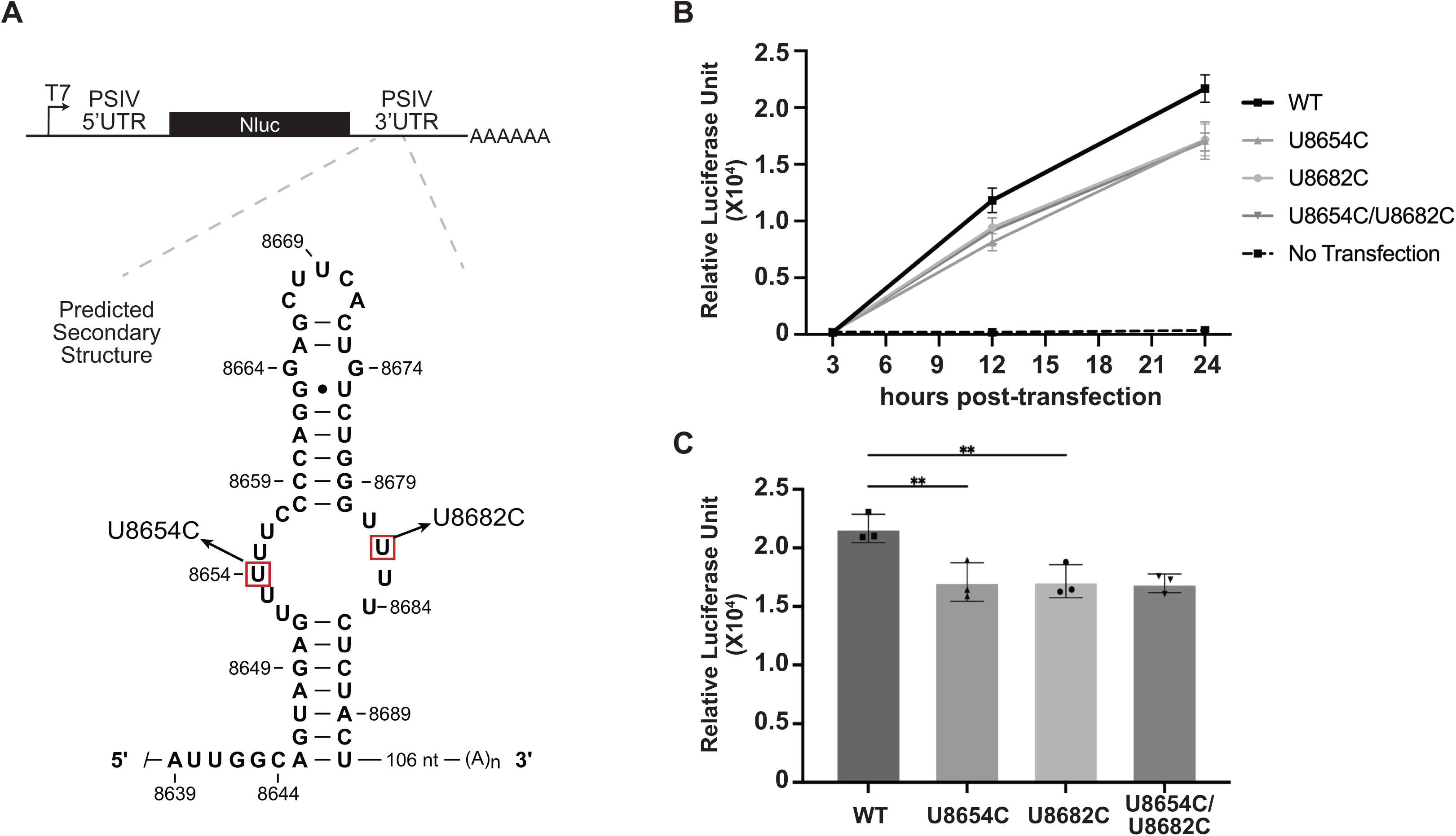
Mutational analysis of the PSIV ENE and its effect on reporter expression. **(A)** Schematic of the PSIV ENE-containing NanoLuc (Nluc) reporter and predicted ENE secondary structure. The U8654C and U8682C point mutations are indicated by red boxes. **(B)** Nluc expression from WT, U8654C, U8682C, and U8654C/U8682C mutant reporters measured at 3, 12, and 24 h after transfection. No-transfection samples were included as a negative control. **(C)** Nluc expression at 24 h for each mutant compared with WT. Data are shown as mean ± standard deviation, at least three independent experiments (one-way ANOVA). ** P value <0.01.

Lastly, we examined the effects of the PSIV ENE-like element in the PSIV-NLuc replicon in S2 cells. Wild-type and mutant PSIV-NLuc replicon RNAs were transfected into S2 cells, and NLuc activity was monitored over time after transfection (Figure 7A, 7B). Compared with the wild-type replicon, which displayed high NLuc activity over time, mutations within the U-rich bulge (U8654C, U8682C and U8654C/U8682C) reduced NLuc activity at the later time points. Together, these experiments are consistent with a model in which the poly(A) tail interacts with the U-rich bulge of the ENE-like element to stabilize the viral RNA and support replicon activity.

**Figure 7.**
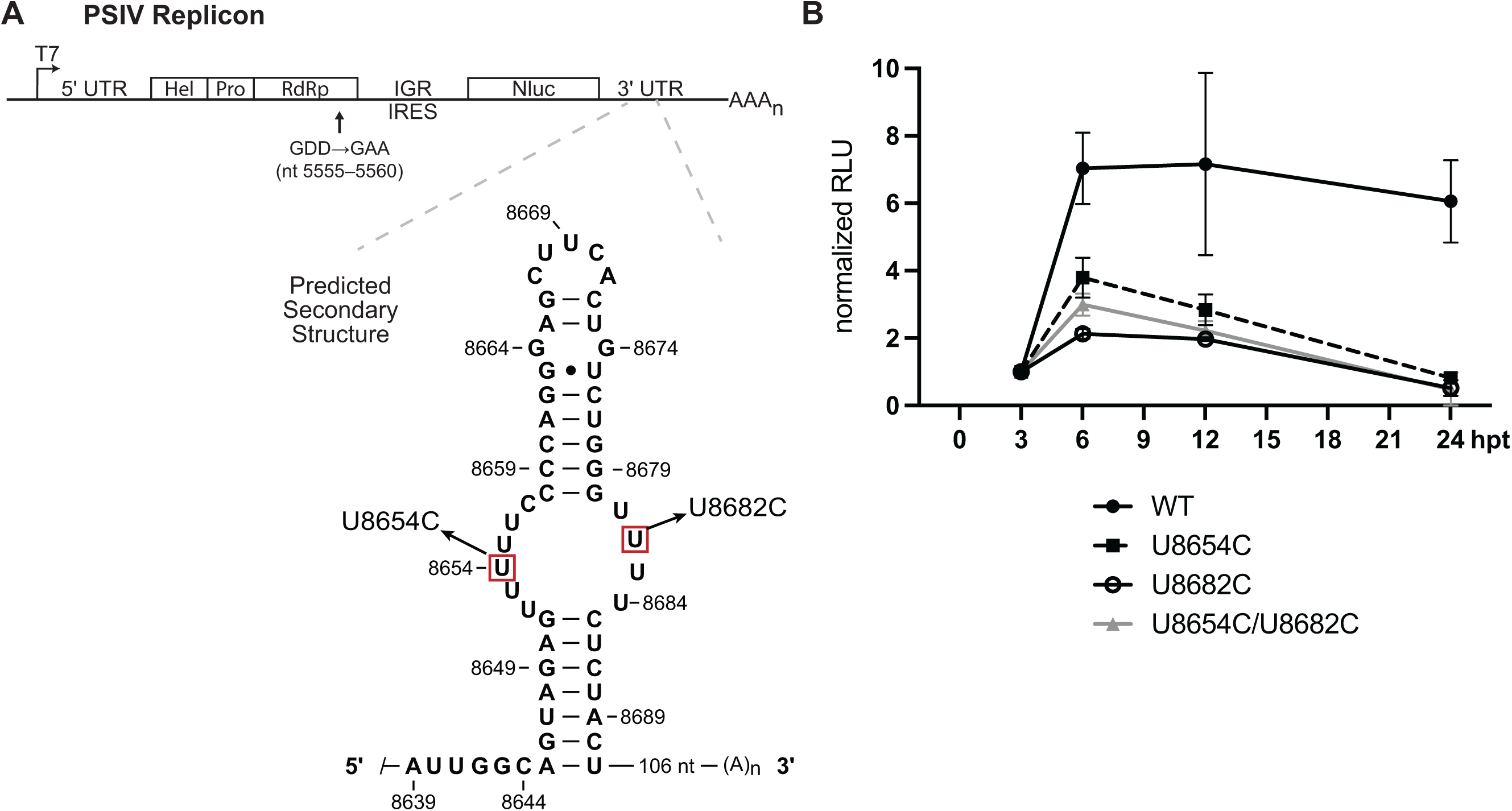
Functional characterization of the PSIV replicon and the predicted ENE. **(A)** Schematic of the PSIV replicon containing the 5′ UTR, helicase (Hel), protease (Pro), RNA-dependent RNA polymerase (RdRp), intergenic region internal ribosome entry site (IGR IRES), NanoLuc (Nluc) reporter, 3′ UTR, and poly(A) tail. The predicted ENE structure within the 3′ UTR is shown, with the U8654C and U8682C point mutations indicated by red boxes. **(B)** NanoLuc assay showing replicon reporter activity over time for WT, U8654C, U8682C, and U8654C/U8682C mutant constructs, with no-transfection samples included as a negative control. Data are shown as mean ± standard deviation, at least three independent experiments (one-way ANOVA). ** P value <0.01.

## DISCUSSION

In this study, we generate a PSIV infectious clone and replicon. To our knowledge, the PSIV clone is the second dicistrovirus clone to be characterized in cultured cells, after CrPV (6), and it extends reverse genetics to a virus of a hemipteran pest. Only PSIV yielded infectious virus, which probably reflects host-specific barriers rather than a single cause. Negative-strand RNA from HhV and SeIV2 shows that the genome was copied, however, structural proteins, assembled virus particles were not produced. These results suggest that HhV and SeIV2 clones can support replication, but nested RT-PCR may score low-level or abortive replication as positive. Translation of viral proteins using infectious clones in Sf21 extracts was also a poor guide to replication in cells. HhV was not translated in extracts but replicated in all three cell lines, and the PSIV polyprotein was not processed in extracts even though the same RNA was infectious in AC20 cells. Host-specific polyprotein processing or structural protein synthesis may therefore limit the iflavirus clones, which could be tested by monitoring structural proteins and by trying additional cell lines or intact insects.

The PSIV-NLuc replicon uncouples genome replication from particle production and gave a quantitative readout that was reduced by mutating the RdRp catalytic residues (Figure 3). This should make it useful for dissecting early steps of the viral life cycle, such as how 5′UTR, intergenic and 3′UTR elements affect translation and replication, and as a framework for agricultural applications. Its limits are that it cannot report on assembly or spread, and that it was tested in Drosophila S2 cells rather than AC20 cells, where infection was shown, because AC20 cells were difficult to maintain. Because the PSIV replicon carries a heterologous gene without producing infectious particles, the replicon should be useful for dissecting how 5′UTR, intergenic and 3′UTR elements affect translation and replication, and it may provide a contained platform for screening host factors and antiviral compounds and a starting point for virus-based tools in agricultural pest control.

The PSIV 3′UTR is predicted to contain a triple-helix element related to ENEs (23). Our binding and mutational data indicate that this element engages the poly(A) tail through its U-rich bulge and flanking stems, and that disrupting the bulge lowers both reporter and replicon activity (Figures 4–7). These results are consistent with the element sequestering the poly(A) tail to stabilize the viral RNA, as described for ENEs (18). In a reporter RNA bearing the natural PSIV 5′ and 3′UTRs, the ENE-like element displayed only modest effects on RNA stability; however, mutations within the U-rich bulge markedly reduced replicon activity (Figures 6, 7). This contrast highlights both the functional importance of the element and how comparatively small differences in RNA stability can translate into substantial effects on viral replication. However, we cannot exclude the possibility that the ENE-like element also plays a more direct role in PSIV replication or translation. Because PSIV replicates in the cytoplasm, our findings extend the evidence that ENE-like elements can function outside the nucleus. Measuring RNA decay and poly(A) tail length in infected cells, together with testing the ENE-like elements predicted in other dicistroviruses (17), would further define the role of this element during infection.

ENEs and ENE-like elements have been shown to stabilize noncoding RNAs, including KSHV PAN RNA and the cellular lncRNAs MALAT1 and MENβ (20). Elements drawn from diverse viral and transposon RNAs also increase the accumulation of reporter transcripts (17), and, most recently, an ENE-like element was shown to enhance the stability and mobilization of an *Arabidopsis* retrotransposon (24). Our results are the first to show that an ENE-like element contributes to the replication of a dicistrovirus positive-sense RNA virus and highlights the growing list of viruses that exploit these types of RNA stability elements (22, 25).

## ACKNOWLEDGEMENTS

We are very grateful to Cindy Goodman (USDA) for generously providing AC20 cells. We appreciate the support from BASF Ag solutions Trait research team (Jessica Monserrate; Duane Lehtinen; Alberto Bressan; Nanasaheb Chougule). This work was supported by CIHR Projects Grant (PJT-206125), D2R Foundation grant (FDN2-A9-96), and NSERC Discovery Grant (RGPIN-2023-03658) to E.J.

## MATERIALS AND METHODS

### Cells

AC20, S2 and Sf9 cells were provided by Cindy Goodman (USDA). S2 cells were maintained in Shields and Sang media with 10% FBS. AC20 Cells were maintained in ExCell-420 media with 10% FBS. Sf9 cells were maintained in Schneider’s media.

### Plasmids

SeIV1 (Spodoptera exigua iflavirus 1, Not 1 and Sac I enzymes) (NC_016405.1), SeIV2 (Spodoptera exigua iflavirus 2, Not 1 and Sac II) (KJ186788.1), PSIV (Plautia stali intestine virus, Kpn I and Sac I enzymes) (NC_003779) and HhV (Halyomorpha halys virus) (NC_022611.1_022611, Not I and Sac II enzymes) were synthesized (Genscript) and cloned downstream of a T7 promoter plasmid. PSIV-NLuc was generated by replacing the ORF2 with NLuc using Gibson assembly. All constructs were sequence-verified (Plasmidsaurus).

### In vitro transcription

Plasmids containing the infectious clones were linearized by Eco53KI or SacII enzyme. Linearized DNA was in vitro transcribed as described (6). RNAs were purified using a silica-based column (Qiagen) and cellulose-based approach (26). RNA integrity was monitored by gel analysis.

For reporter RNAs, RNA was in vitro transcribed from PCR-amplified synthetic DNA fragments (Twist Biosciences). The 3’UTR or triple helix elements are from PSIV (NC_003779.1), KSHV (NC_009333.1) and EVD (AT5TE20395). PCR amplification includes the T7 promoter and a 3’ poly A tail with varying lengths. RNA was purified with a Monarch RNA Cleanup Kit (NEB), then its concentration was measured by NanoDrop (Thermo Scientific) and quality assessed by denaturing gel electrophoresis. RNA was aliquoted and stored at -20 °C.

### In vitro translation

In vitro transcribed RNA was incubated in Sf21 extracts (Promega) with [35S]-methionine. Reactions were either analyzed by SDS-PAGE analysis followed by phosphorimager analysis or by monitoring NLuc enzymatic activity (Promega).

### Transfection

Transfection of in vitro-synthesized RNA into insect derived cell lines (∼60-70% confluency) was performed using transfection agents as per the manufacturer’s instructions. Briefly, cells were transfected in media without FBS. Transfection was carried out for four hours, then media was replaced with fresh media containing FBS.

Cells were monitored for cytopathic effects (CPE).

### RT-PCR

Negative strand RNA detection was monitored by a nested RT-PCR analysis (27).

Primers used were as follows:

CrPV clone: RT-Primer: 5′-CTATGGATCCATGGGAGAAGATCAGCAAAT-3′

PCR Primer 1: 5′-CTATGGATCCATGGGAGAAG-3′

PCR Primer 2: 5′-GTGGCTGAAATACTATCTCTGG-3′

PSIV clone: RT primer: 5’-CTATGGATCC AGAATGGTCTCAATGAGACC-3’

PCR PRIMER 1: 5’-CTATGGATCC AGAATGGTCT-3’

PCR PRIMER 2: 5’-GTGAAGCTGTTAACCGGAAG-3’

HhV clone: RT primer: 5’-CTATGGATCC GGTTCTGTGTTTACCACTAC-3’

PCR PRIMER 1: 5’-CTATGGATCC GGTTCTGTGT-3’

PCR PRIMER 2: 5’-ATTTCTTGCCACTGGAGAGC-3’

SeIV1 clone: RT primer: 5’-CTATGGATCC TGGATTCGTGGACGTGACGG-3’

PCR PRIMER 1: 5’-CTATGGATCC TGGATTCGTG-3’

PCR PRIMER 2: 5’-CTACCGACGTAGAGATTACC-3’

SeIV2 clone:RT primer: 5’-CTATGGATCC GGATCGATGTAAATATCTGAG-3’

PCR PRIMER 1: 5’-CTATGGATCC GGATCGATGT-3’

PCR PRIMER 2: 5’-AGATTTCACCTCGTTCATCC-3’

### Native Gel Shift Assay

In a folding buffer (10 mM Tris-HCl pH 7, 10 mM MgCl_2_), 50 ng of RNA was denatured with or without poly(A)_20_ (GenScript) at 95 °C for 3 minutes, then samples were allowed to refold by cooling at a rate of 0.2 °C per 5 seconds over 30 minutes. RNA was then resolved on nondenaturing 10% polyacrylamide gels (50 mM Tris, 41.6 mM boric acid, and 10 mM MgCl_2_). Gels were stained with SYBR Gold (Invitrogen) and imaged with an Amersham Typhoon imager (Cytiva).

### Thermal Denaturation Assay

3 μM RNA was denatured in a folding buffer (10 mM Tris-HCl pH 7, 10 mM MgCl_2_) with or without poly(A)_20_ at 95 °C for 3 minutes, then samples were allowed to refold by cooling at a rate of 0.2 °C per 5 seconds over 30 minutes all in MicroAmp^TM^ Fast 96-well Reaction Plates (0.1 mL) (Applied Biosystems). 1× SYBR Gold (Invitrogen) was then added, and the plates were heated from 50 °C to 95 °C at a rate of 0.3 °C/min in a StepOnePlus qPCR machine (Applied Biosystems). During the temperature ramp, fluorescence signal from each well was measured using a SYBR Green filter. Fluorescence and temperature data were analyzed using Prism (GraphPad). The negative derivative of fluorescence signal with respect to temperature (−ΔRFU/ΔT) was calculated for each curve, and the data were smoothed twice using the Savitzky-Golay method before plotting. Smoothing was done over ∼3 ℃ windows for the first round and ∼1 ℃ windows for the second, and 2^nd^ order smoothing was used for both rounds to reduce noise in the data.

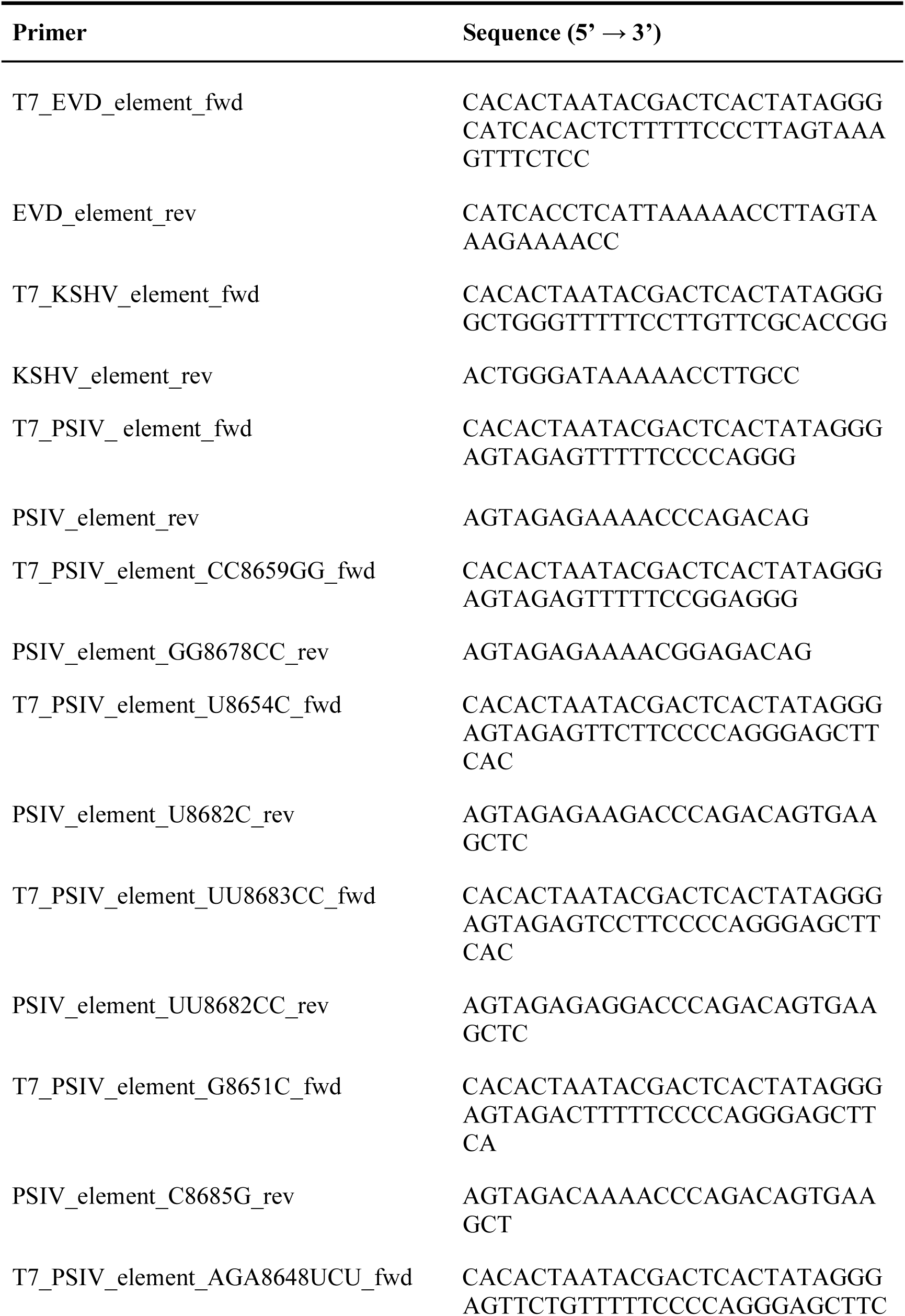
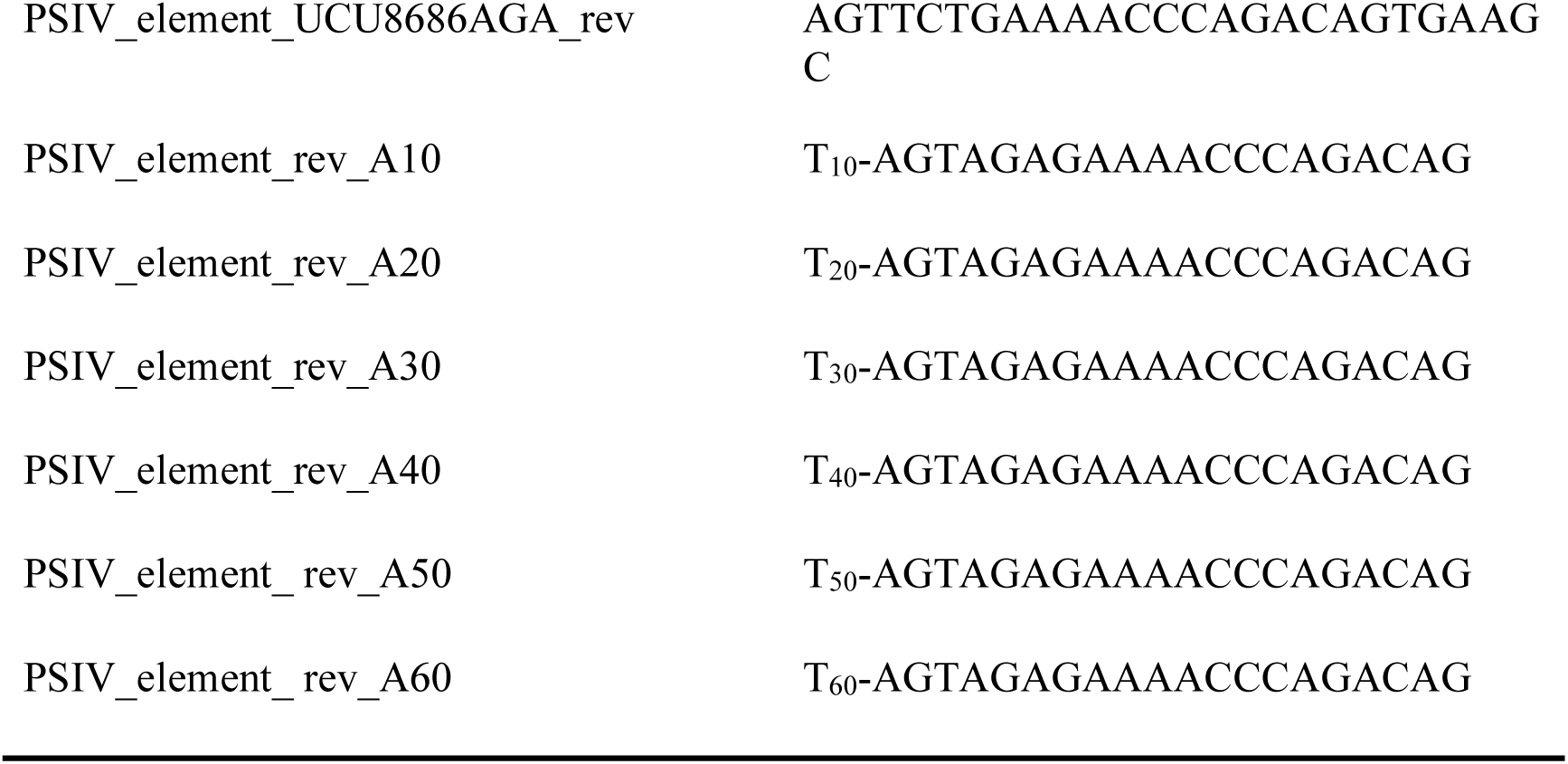

